# Systems-level combinatorial interaction of cell death programs

**DOI:** 10.64898/2026.11.29.770071

**Authors:** Hengyu Li, Yikang Guan, Jing Li, Andrew Ly, Daphne Nguyen, Alexander Harry Burton, Alice Tao, Shiyu Xia

## Abstract

Cells can die through more than ten regulated programs identified to date, with most studies focusing on these programs in isolation despite their coexistence within tissues. To understand how death programs act collectively, we developed a dynamical framework to investigate how mixtures of apoptosis, pyroptosis, and ferroptosis shape tissue-level outcomes through their distinct but overlapping contributions to direct cell removal, immune activation, and oxidative effects. We began by examining a reductionist system involving apoptosis and pyroptosis, showing that gradual changes in cell death kinetics, effector coupling, or population composition can produce sharp transitions in system-level outputs. Extending the model to include ferroptosis as a third death program revealed that mixed compositions can generate immune-dominant, oxidative-dominant, or combined immune-oxidative control and exhibit synergistic or antagonistic effects on a model tumor relative to a log-additive reference. These collective behaviors are robust across a range of kinetic parameters, and key dynamical features persist even when death programs share downstream effects or dynamically interconvert. We further demonstrated that the order and timing of program activation diversify transient tumor dynamics and cumulative effector exposure, even when endpoint tumor burdens are similar. Therefore, the identities, relative proportions, functional coupling, and timing of cell death programs jointly shape systems-level outcomes beyond the overall extent of cell death.

## Introduction

Why do cells have so many ways to die? Cells can die through multiple regulated pathways, including apoptosis, pyroptosis, and ferroptosis (1–5). These programs differ not only in their molecular mechanisms but also in their tissue-level consequences (6–9). Apoptosis commonly enables controlled cell removal with comparatively limited inflammatory signaling when dying cells are efficiently cleared, although its immunological effects depend on cellular context and the death-inducing stimulus (10, 11). Pyroptosis rapidly releases inflammatory mediators and recruits immune cells, whereas ferroptosis couples iron-dependent lipid peroxidation to oxidative tissue damage and inflammatory remodeling (12–22). Through these distinct outputs, regulated cell death programs shape development, host defense, tissue homeostasis, and disease progression (1).

Extensive mechanistic work has defined individual regulated cell-death pathways, whereas much less is understood about how multiple death programs jointly shape tissue-level outcomes. In living tissues, however, multiple death programs typically coexist and interact (23–27). During infection, pyroptotic immune cells release inflammatory signals, while neighboring cells undergo apoptosis or ferroptosis under distinct stress conditions (27–29). Tumors contain heterogeneous mixtures of apoptotic, pyroptotic, and ferroptotic cells arising from oncogenic stress, immune attack, metabolic dysfunction, and therapeutic intervention (13, 26, 30–33). In neurodegenerative disease, ferroptotic neuronal death can coexist with apoptotic cell loss and pyroptosis-driven neuroinflammation in glial populations (34–38). Thus, tissues often contain mixtures of death programs whose aggregate consequences cannot be inferred from any single pathway alone.

Beyond crosstalk among death programs at molecular and cellular levels, these programs differ functionally in the extent to which they promote direct cell removal, amplify immunity, or propagate oxidative damage. Their coexistence may therefore reshape population-level dynamics even when the overall extent of cell killing is similar (39, 40). In this context, variables of interest include the proportions of cells dying via each program, the strength of their functional effects, and the order and temporal features of program activation. Despite pharmacological and synthetic biology approaches that selectively activate individual pathways, it remains challenging to quantitatively control these variables when multiple death programs are engaged (41–46). In vivo conditions further introduce spatial heterogeneity, feedback regulation, and dynamically evolving microenvironments (47–50), motivating a quantitative systematic exploration of multidimensional death-state space to guide experimental studies.

Here, we developed a quantitative dynamical framework to examine how combinations of cell death programs shape collective systems outcomes. Rather than modeling the molecular machinery underlying individual cell death programs, we focused on their functional consequences at the population level. We selected apoptosis, pyroptosis, and ferroptosis as representative death programs because they predominantly mediate direct cell removal, inflammatory immune activation, and oxidative propagation, respectively (1–4). Starting from these contrasting functional effects, we progressively introduced additional layers of biological complexity, including overlapping downstream effects and dynamic coupling among death programs. This approach allowed us to identify collective dynamical behaviors and examine how they depend on the composition of dying cell populations, the strength of individual programs, and the timing of their activation. These outcomes therefore depend not only on how many cells die, but also on which death programs are activated, in what proportions, how strongly, and when.

## Results

### A quantitative framework captures interactions among cell death programs

We developed a quantitative framework to investigate how distinct cell death programs collectively shape population-level dynamics. Using a proliferative tumor population as a representative setting, we first considered two immunologically contrasting death programs, apoptosis and pyroptosis (**Fig. 1A**). Apoptosis-prone cells tend to undergo autonomous removal, whereas pyroptosis-prone cells additionally generate immune activity that can eliminate neighboring cells (13, 14). We refer to cells not initially assigned to either autonomous death program as non-programmed cells. By distinguishing autonomous cell death from the non-cell-autonomous killing of neighboring cells, this framework allows us to investigate how distinct death programs interact functionally within a shared population.

We next developed a tractable quantitative model that preserves the interactions between autonomous death and secondary immune-mediated killing while limiting poorly constrained parameters. The broader starting network included proliferative growth, background death, autonomous programmed death, immune modulation, and immune-mediated killing across multiple populations (**Fig. S1A**). We used three context-specific assumptions to retain the core distinction between direct apoptotic removal and pyroptosis-driven immune activation. First, background death proceeds slowly relative to programmed and immune-mediated killing over the modeled interval. Second, cells execute their own death program before immune engagement becomes substantial, so apoptosis- and pyroptosis-prone cells die predominantly through their assigned programs. Third, apoptotic death is treated as comparatively non-inflammatory, and as a first order baseline, does not directly change immune activity (13, 14). These assumptions define a tractable reference regime that emphasizes preferential downstream coupling rather than universal or mutually exclusive biological properties of apoptosis, pyroptosis, or tissue immunity. The model therefore tracks four quantities: apoptosis-prone cells (*A*) , pyroptosis-prone cells (*P*), non-programmed cells (*N*), and immune activity (*I*). Apoptosis removes *A* directly. Pyroptosis-prone cells die autonomously and generate *I* as they do. Immune activity kills *N* and decays at a rate *δ*_I_ (**Fig. 1B**).

Translating this network into ordinary differential equations with mass-action kinetics and logistic growth limitation (**Fig. S1B**), we examined how the strength of pyroptosis-driven immune activation influences tumor outcome. We defined tumor control as a final tumor burden no greater than its initial value and tumor escape as a final tumor burden exceeding its initial value. Interestingly, gradually increasing pyroptosis-to-immunity coupling, *k_I,P_*, produced a sharp transition between these two outcomes. Strong coupling drove an early immune response that reduced tumor burden to near zero within the modeled interval, whereas weaker coupling produced transient suppression followed by immune decay and tumor regrowth (**Fig. 1C**).

The emergence of this sharp transition raises an intriguing question about whether it reflects a particular balance of kinetic parameters or a more general dynamical feature of the interacting death programs. Varying immune-mediated killing strength, immune-activity decay, or tumor proliferation shifted the location of the escape-control boundary without abolishing it (**Fig. S1E**). Remarkably, the transition persisted across all 100 randomly sampled parameter combinations in which these three parameters were varied simultaneously, although its location spanned more than an order of magnitude in pyroptosis-to-immunity coupling (0.0228-0.2919; median, 0.0849). Thus, while the emergence of the escape-control transition was robust across the tested kinetic regimes, its exact location was jointly determined by tumor growth and immune-effector kinetics rather than by pyroptosis-to-immunity coupling alone.

Having established that tumor outcome depends on the strength of immune activation, we next asked whether the functional consequences of immune-mediated cell death could themselves influence tumor control. Depending on the mode of death, cells eliminated by immunity may generate additional inflammatory signals and thereby amplify the immune response (13, 26, 51, 52). Predominantly non-inflammatory routing limited secondary immune amplification and permitted escape, whereas increasing the fraction routed to a pyroptosis-like inflammatory outcome amplified and prolonged immune activity, reduced tumor burden, and could generate a delayed secondary peak through transient positive feedback (**Fig. 1D, S1C**). Thus, the escape-control transition can be governed not only by the initial generation of immune activity but also by its subsequent amplification through secondary cell death.

Beyond the strength and amplification of immune activity, its timing may also influence whether the tumor escapes or is controlled. Because immune engagement following pyroptotic death is not instantaneous, we introduced a time-dependent gate to represent the progressive establishment of immune activity. Increasing the immune-engagement delay prolonged tumor persistence and shifted the escape-control boundary toward stronger pyroptosis-to-immunity coupling. Consequently, at coupling strengths near this boundary, changing the timing of immune engagement alone could switch the system between tumor control and escape (**Fig. 1E, S1D**). This relationship was largely preserved when the sigmoidal engagement function was replaced with linear or exponential functions, or when the width of the sigmoidal transition varied from 0.5- to 2-fold its baseline value (**Fig. S1G, S1H**). Together, these findings reveal how the strength, amplification, and timing of immune activity provide distinct means of shaping collective tumor outcomes.

The preceding analyses establish the escape-control transition as a prominent dynamical feature of interacting apoptotic and pyroptotic cell populations. However, the downstream effects of these two death programs are not mutually exclusive in biological systems. Apoptotic cell death, for instance, can also generate inflammatory or immunogenic signals in a context-dependent manner (51–54). To examine how overlapping functional effects influence the escape-control transition, we introduced an additional immune output from apoptosis-prone cells, scaled by a relative crosstalk strength. Increasing the contribution of apoptosis to immune activation shifted the pyroptosis-to-immunity coupling required for tumor control without abolishing the threshold-like transition (**Fig. 1F, S1F**). Thus, the emergence of this collective behavior does not require the downstream effects of apoptosis and pyroptosis to be completely distinct.

Beyond sharing downstream effects, distinct cell death programs can also be dynamically coupled at the cellular level. An intriguing example is PANoptosis, in which apoptotic, pyroptotic, and necroptotic machinery can be coordinately engaged (24, 25, 55–58). Inspired by this biological phenomenon, we extended our population-level framework to include a necroptosis-like inflammatory state and allowed cells to dynamically interconvert among apoptosis-, pyroptosis-, and necroptosis-like states. Increasing the coupling strength redistributed cells among these states and shifted the escape-control boundary. Nevertheless, the threshold-like transition persisted across the tested range of coupling strengths (**Fig. S1I**). Together with our analyses of overlapping downstream effects, these findings suggest that the emergence of the escape-control transition is not contingent on strict functional separation or fixed identities of individual cell death programs.

**Fig. 1.**
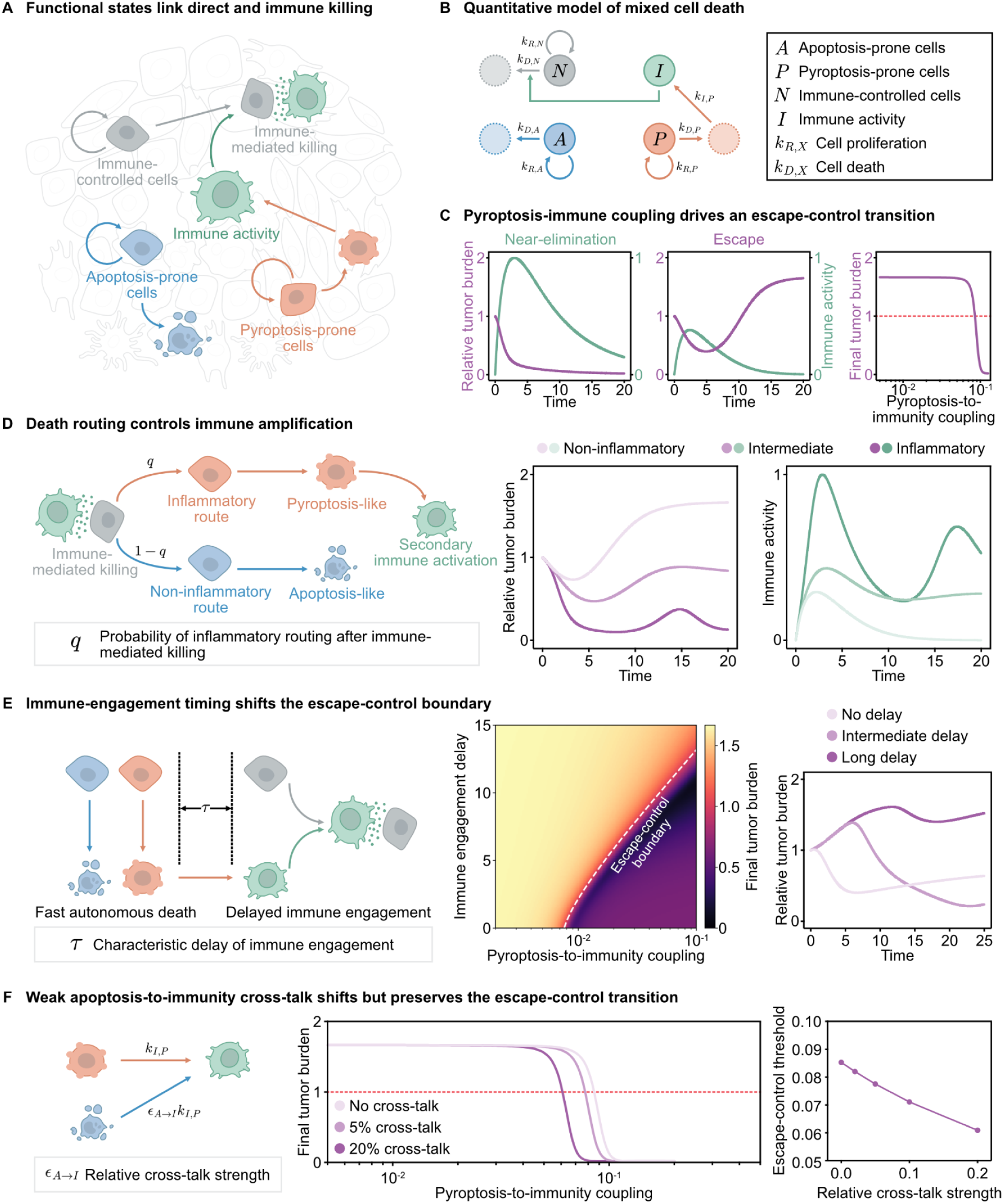
A quantitative framework captures interactions among cell death programs. **(A)** Apoptosis-prone cells undergo autonomous removal, whereas pyroptosis-prone cells undergo autonomous death while generating immune activity. The resulting immune activity eliminates a third population not assigned to either autonomous death program, which we refer to as non-programmed cells. **(B)** The quantitative model tracks apoptosis-prone cells (*A*), pyroptosis-prone cells (*P*), non-programmed cells (*N*), and immune activity (*I*). Tumor-cell populations proliferate under shared logistic growth limitation; *A and P* undergo autonomous death; *P* generates *I*; and *I* eliminates *N* while decaying over time. **(C)** At the baseline kinetic parameter set, increasing pyroptosis-to-immunity coupling moves the system across a sharp transition between tumor escape and control. Strong coupling reduces tumor burden to near zero within the modeled interval, whereas weaker coupling permits regrowth after transient suppression. Relative tumor burden is defined as *T*(t)/*T*_0_, where *T = A+P+N*. The red dashed line denotes *T*_final_/*T*_0_ = 1, which defines the operational escape-control boundary. Immune activity is normalized to the maximum value across the indicated simulation conditions. **(D)** In the death-outcome extension, a fraction *q* of immune-mediated deaths in *N* is assigned to a pyroptosis-like inflammatory outcome, whereas the remaining fraction 1-*q* is assigned to an apoptosis-like non-inflammatory outcome. Increasing the fraction routed to the inflammatory outcome amplifies and prolongs immune activity, reduces tumor burden, and can generate a delayed secondary immune peak through transient positive feedback. **(E)** Immune-engagement delay was varied together with pyroptosis-to-immunity coupling. A sigmoidal delay gate centered at the characteristic immune-engagement time τ delays both pyroptosis-driven immune activation and immune-mediated killing. Increasing delay shifts the escape-control boundary toward stronger pyroptosis-to-immunity coupling, such that timing can alter tumor outcome within specific coupling regimes. The white dashed curve denotes *T*_final_/*T*_0_ = 1 . Representative trajectories illustrate the corresponding changes in tumor dynamics. **(F)** In the cross-talk extension, apoptosis-prone cells additionally generate immune activity with relative strength 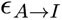. The limit 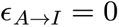 recovers the baseline model. Increasing apoptosis-to-immunity cross-talk shifts the location of the escape-control boundary but preserves the threshold-like transition across the tested range. The red dashed line denotes *T*_final_/*T*_0_ = 1.

### Apoptosis and pyroptosis generate a cell killing-immune exposure tradeoff

The sharp transition in tumor outcome raises the possibility that tumor control and the extent of immune activation may not change proportionally, prompting us to examine the relationship between cell killing and immune exposure. Within the model, tumor control required coordinated contributions from apoptotic removal and pyroptosis-driven immune killing, whereas immune activity was generated primarily by pyroptosis and was indirectly modulated by apoptotic depletion. We independently varied apoptosis strength, *k_D,A_*, and pyroptosis-to-immunity coupling, *k_I,P_*, and quantified final tumor burden, peak immune activity, and a modeled inflammatory exposure cost based on cumulative immune activity (**Fig. 2A**). Increasing *k_I,P_* strengthened immune-mediated killing of the non-programmed population, whereas increasing *k_D,A_* directly depleted apoptosis-prone cells, which were not subject to immune-mediated killing. Insufficient apoptosis strength allowed apoptosis-prone cells to persist and proliferate outside immune control, preventing total tumor control even under strong pyroptosis-to-immunity coupling. Stronger apoptotic killing might be expected to reduce inflammation by clearing the tumor faster. At high pyroptosis-to-immunity coupling it did the opposite, increasing cumulative immune exposure and therefore the modeled inflammatory exposure cost. In the shared carrying-capacity model, apoptotic depletion relieved population-level competition, so pyroptosis-prone cells persisted longer and sustained immune activity.

The contrasting effects of apoptosis and pyroptosis on tumor burden and immune activity suggest that maximal tumor control and minimal immune exposure may not be achieved under the same conditions. To systematically explore this tradeoff, we defined an efficacy-exposure score that rewards tumor control while penalizing cumulative immune activity. Using a saturating exposure-cost function, we identified a region of parameter space achieving at least 80% of the maximum score (**Fig. 2B**). Here, the exposure cost increases with cumulative immune activity, whereas the composite score increases with tumor-control benefit and decreases with modeled inflammatory exposure. Apoptosis strength had to exceed a minimum level to enable tumor control, whereas intermediate-to-high values supported the high-scoring region within the scanned parameter range. Pyroptosis-to-immunity coupling also exhibited a bounded high-scoring range. The apoptosis-dominant regime produced rapid initial tumor reduction, but weak immune support allowed the residual non-programmed population to recover. The pyroptosis-dependent regime generated the strongest immune response, which subsequently resolved as the pyroptosis-prone population was depleted and immune activity decayed. However, because apoptosis-prone cells were not subject to immune-mediated killing, insufficient apoptotic removal allowed surviving cells to continue proliferating, preventing sustained control over the modeled interval. The balanced regime combined sufficient direct removal with sufficient immune support, producing the lowest endpoint tumor burden among the representative regimes without maximizing cumulative immune exposure.

Beyond kinetic strength, initial death-program composition produced a sharp transition in tumor outcome while cumulative immune exposure increased progressively. Holding *A*_0_ + *P*_0_ and *N_0_* fixed and varying only the initial pyroptosis-prone fraction *f_P_* showed that cumulative immune activity increased progressively, whereas final tumor burden remained largely unchanged before switching sharply near 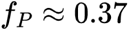. This transition arose because the pyroptosis-prone population underwent autonomous removal, whereas control of the non-programmed population required immune-mediated killing to exceed its residual proliferation (**Fig. 2C-D**). Under the baseline score definition, the efficacy-exposure score peaked at 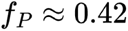, just beyond the composition-dependent escape-control transition, where immune activity was sufficient for tumor control without the larger cumulative exposure associated with higher pyroptosis-prone fractions (**Fig. S2C**).

The existence of high-scoring conditions near the escape-control boundary suggests that this transition may help organize the tradeoff between tumor control and immune exposure. To examine how this relationship depends on the definition of exposure cost, we varied the exposure sensitivity over a 16-fold range, replaced the saturating exposure-cost function with a linear function, and varied the high-score cutoff from 70% to 90%. Although these changes shifted the maximum-score conditions and altered the extent of the high-scoring regions, the underlying efficacy-exposure tradeoff remained evident (**Fig. S2A-C**). In particular, high-scoring death-program compositions tended to remain near the escape-control boundary despite changes in the scoring function.

Motivated by observations that apoptotic death can transition to inflammatory or lytic outcomes (26, 59, 60), we modeled a conversion extension in which a fraction *η* of apoptotic death flux was routed into a transient, non-proliferative inflammatory-remnant state, *S*, that generated immune activity. This added inflammatory route could shift an initially immune-cold system from tumor escape to control. In an apoptosis-dominant tumor that remained in the escape regime at the basal coupling strength, increasing *η* progressively enhanced immune activity, whereas final tumor burden switched sharply from escape to control near 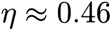 (**Fig. 2E, S2D-E**).

Together, these analyses reveal how the interplay between autonomous cell removal and non-cell-autonomous immune killing shapes the relationship between tumor control and immune exposure. Whereas cumulative immune exposure changes progressively with death-program composition and inflammatory conversion, tumor outcome can change abruptly when immune-mediated killing becomes sufficient to overcome tumor proliferation. These contrasting behaviors give rise to an efficacy-exposure tradeoff that varies with the composition and functional properties of death programs. Our exposure-based scores shed light on the conditions of cell death programming that favor tumor control while limiting immune exposure, with the quantitative relationship between immune exposure and tissue toxicity remaining an important subject for experimental investigation.

**Fig. 2.**
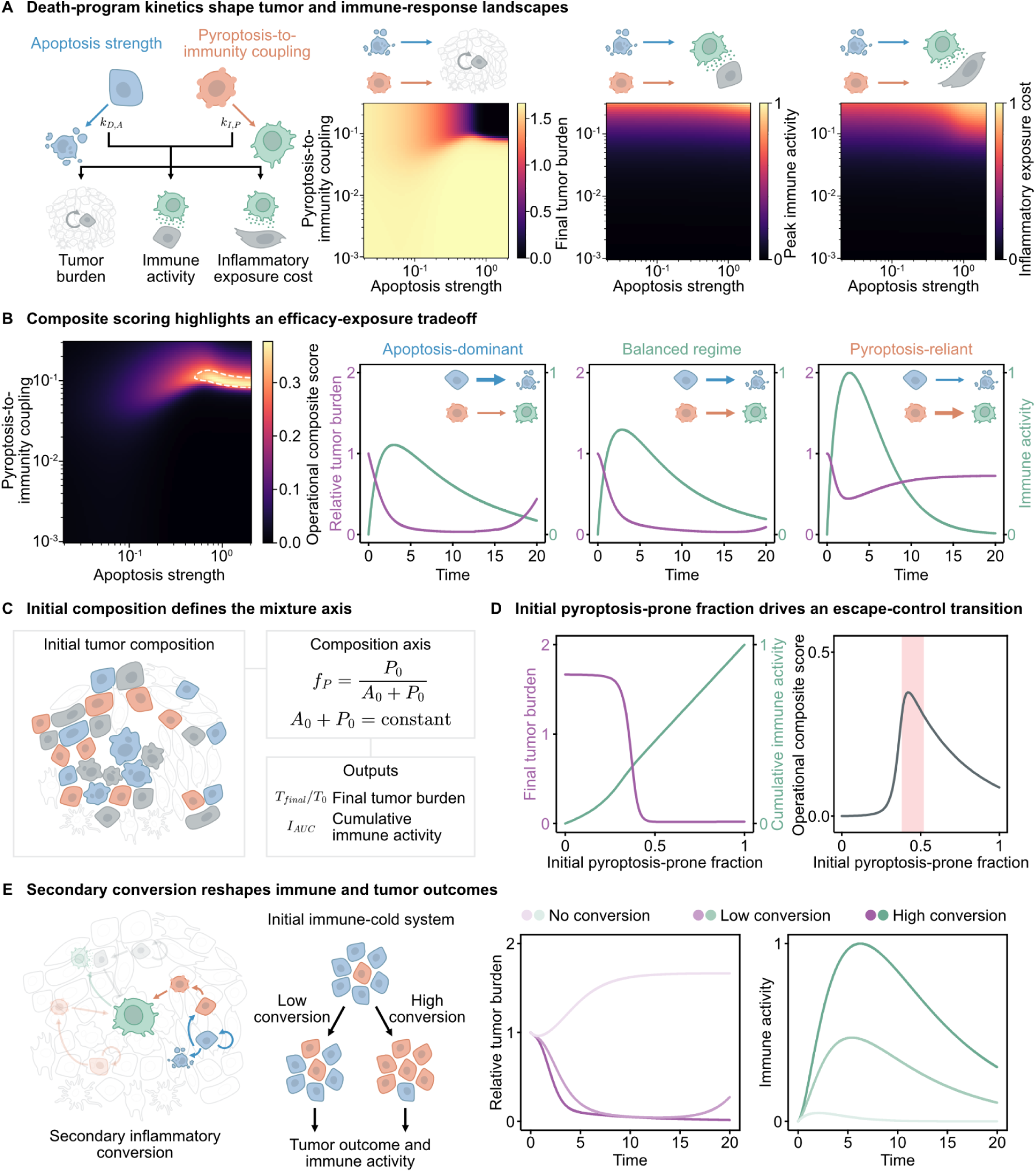
Apoptosis and pyroptosis generate a cell killing-immune exposure tradeoff. **(A)** Apoptosis strength, *k_D,A_*, and pyroptosis-to-immunity coupling, *k_I,P_*, were varied independently to generate landscapes of final tumor burden, peak immune activity, and modeled inflammatory exposure cost derived from cumulative immune activity. Peak immune activity was normalized to the maximum value across the indicated parameter scan, whereas the inflammatory exposure cost was calculated from unnormalized cumulative immune activity. **(B)** The efficacy-exposure score combines tumor-control benefit with a saturating exposure-cost function based on cumulative immune activity. The white dashed contour denotes parameter combinations achieving at least 80% of the maximum score. Representative trajectories illustrate apoptosis-dominant, balanced, and pyroptosis-reliant regimes. The balanced regime produced the lowest endpoint tumor burden among the representative conditions without maximizing cumulative immune exposure. **(C)** Initial death-program composition was parameterized by the pyroptosis-prone fraction, *f_P_* = *P_0_*/(*A*_0_+*P*_0_), while the total programmed-cell population, *A*_0_+*P*_0_, and the non-programmed population, *N_0_*, were held fixed. Outputs were quantified as final relative tumor burden, *T*_final_/*T_0_* , and cumulative immune activity, *I_AUC_*. **(D)** Increasing the initial pyroptosis-prone fraction progressively increased cumulative immune activity but produced a sharp transition in final tumor burden from escape to control. The efficacy-exposure score peaked just beyond this transition, where immune activity was sufficient for tumor control without the greater cumulative exposure associated with higher pyroptosis-prone fractions. The shaded region denotes conditions reaching at least 80% of the maximum score. **(E)** In the secondary-conversion extension, a fraction *η* of apoptotic death flux was routed into a transient, non-proliferative inflammatory-remnant state, *S* , that generated immune activity. Increasing the conversion fraction progressively enhanced immune activity, whereas endpoint tumor burden switched sharply from escape to control in the initial immune-cold system.

### Ferroptosis provides an additional effector mechanism and non-additive control

The interplay between direct cell removal and immune-mediated killing raises the question of how collective cell death dynamics change when an additional effector mechanism is introduced. To address this question, we added ferroptosis as a third death program preferentially coupled to oxidative activity, complementing direct apoptotic removal and pyroptosis-driven immune activation (9, 13, 14, 40, 43). Ferroptosis-prone cells *F* proliferated and underwent autonomous death while generating oxidative activity *R*, which decayed over time and mediated killing of the non-programmed population *N* in parallel with immune-mediated killing (**Fig. S3A**). This additional effector mechanism expanded the apoptosis-pyroptosis mixture axis into a ternary composition space in which multiple modes of cell killing could act together.

Within the illustrated parameter regime, varying the initial ternary allocation of apoptosis-, pyroptosis-, and ferroptosis-prone cells while holding the total death-programmed and non-programmed populations fixed produced a sharp composition-dependent boundary between tumor escape and control (**Fig. 3A**). The pure-apoptosis state resulted in escape, the pure-pyroptosis state produced the lowest endpoint tumor burden, and the pure-ferroptosis state produced an intermediate outcome, whereas immune and oxidative activities were preferentially elevated in pyroptosis- and ferroptosis-rich compositions, respectively, consistent with the assigned preferential effector couplings. To summarize the model-defined efficacy-exposure tradeoff between tumor control and effector exposure, we combined tumor-control benefit with a saturating effector-exposure cost based on cumulative immune and oxidative activity. Under the baseline exposure weighting and score definition, the resulting efficacy-exposure score identified a high-scoring ferroptosis-rich region with a small pyroptosis-prone contribution (**Fig. 3B**). Under this baseline definition, these mixtures improved tumor control relative to pure ferroptosis without incurring the higher modeled effector-exposure cost associated with pure pyroptosis, yielding a higher operational composite score than any pure-program state within the scanned landscape.

Because the relative scaling of immune and oxidative exposure is operational rather than experimentally calibrated, we next tested the sensitivity of the score landscape to these assumptions. Varying the relative immune- and oxidative-exposure weights shifted the maximum-score composition substantially (**Fig. S3B**). The maximum-score composition also changed with immune- and oxidative-effector killing strengths and decay rates (**Fig. S3C-D**). Nevertheless, when a substantive mixed composition was defined as having at least two death-program fractions ≥ 0.10, the best mixed composition outperformed the best pure-program state in 21 of 25 exposure-weight combinations and in all tested effector-killing and effector-decay conditions (**Fig. S3C-E**). Thus, although the specific composition maximizing the score depends on the underlying kinetics and exposure weighting, combining functionally distinct death programs can provide an advantage in balancing tumor control and effector exposure across diverse conditions.

The ability of mixed death-program compositions to achieve distinct collective outcomes raises a further question about whether the contributions of individual death programs are additive. To address this question, we compared the final tumor burden of mixed compositions with a log-additive reference constructed from the three pure-program states. Mixtures leaving less tumor than expected from this reference were classified as synergistic for tumor control (Δ*_T_* < 0), whereas those leaving more tumor were classified as antagonistic (Δ_T_ > 0). Interestingly, pyroptosis-ferroptosis-rich mixtures exhibited synergy, whereas apoptosis-pyroptosis-rich mixtures exhibited antagonism (**Fig. 3C**). These contrasting behaviors arose because pyroptosis-driven immune activity and ferroptosis-driven oxidative activity both acted on the non-programmed population *N*, whereas apoptosis removed only its assigned population without introducing an additional route for controlling *N*.

Within this preferential-coupling architecture, endpoint tumor burden alone did not identify the dominant modeled effector route. Similar final tumor burdens arose through immune-dominant, oxidative-dominant, or combined immune-oxidative control (**Fig. 3D**). Increasing death-program penetrance, 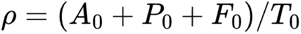 , defined as the fraction of the initial tumor assigned to one of the three autonomous death programs, expanded the composition range supporting tumor control (**Fig. 3E**). Effector coupling strengths further reshaped the tumor-control boundary. Increasing either pyroptosis-to-immunity or ferroptosis-to-oxidative coupling independently expanded the tumor-control region, whereas strengthening both produced the broadest control landscape (**Fig. 3F**).

Our analyses of apoptosis and pyroptosis revealed that overlapping downstream effects do not abolish the escape-control transition. We therefore asked whether the more diverse collective behaviors emerging from three interacting death programs exhibit similar robustness. Allowing pyroptosis-prone cells to generate oxidative activity and ferroptosis-prone cells to generate immune activity shifted the quantitative boundaries between dynamical regimes but largely preserved their organization. Even at a relative crosstalk strength of 0.10, tumor-control classification, the sign of non-additivity, and effector-control classification each retained greater than 90% agreement with the corresponding baseline classification (**Fig. S3F**). Thus, the emergence of distinct effector-control regimes and non-additive interactions among death programs does not require complete functional separation of their downstream effects.

Together, these findings reveal how combining death programs with distinct functional effects can diversify collective outcomes beyond the contributions of individual programs. Changes in death-program composition, penetrance, and effector coupling can not only shift the system between tumor escape and control but also determine the dominant effector mechanism and whether the combined effects are synergistic or antagonistic.

**Fig. 3.**
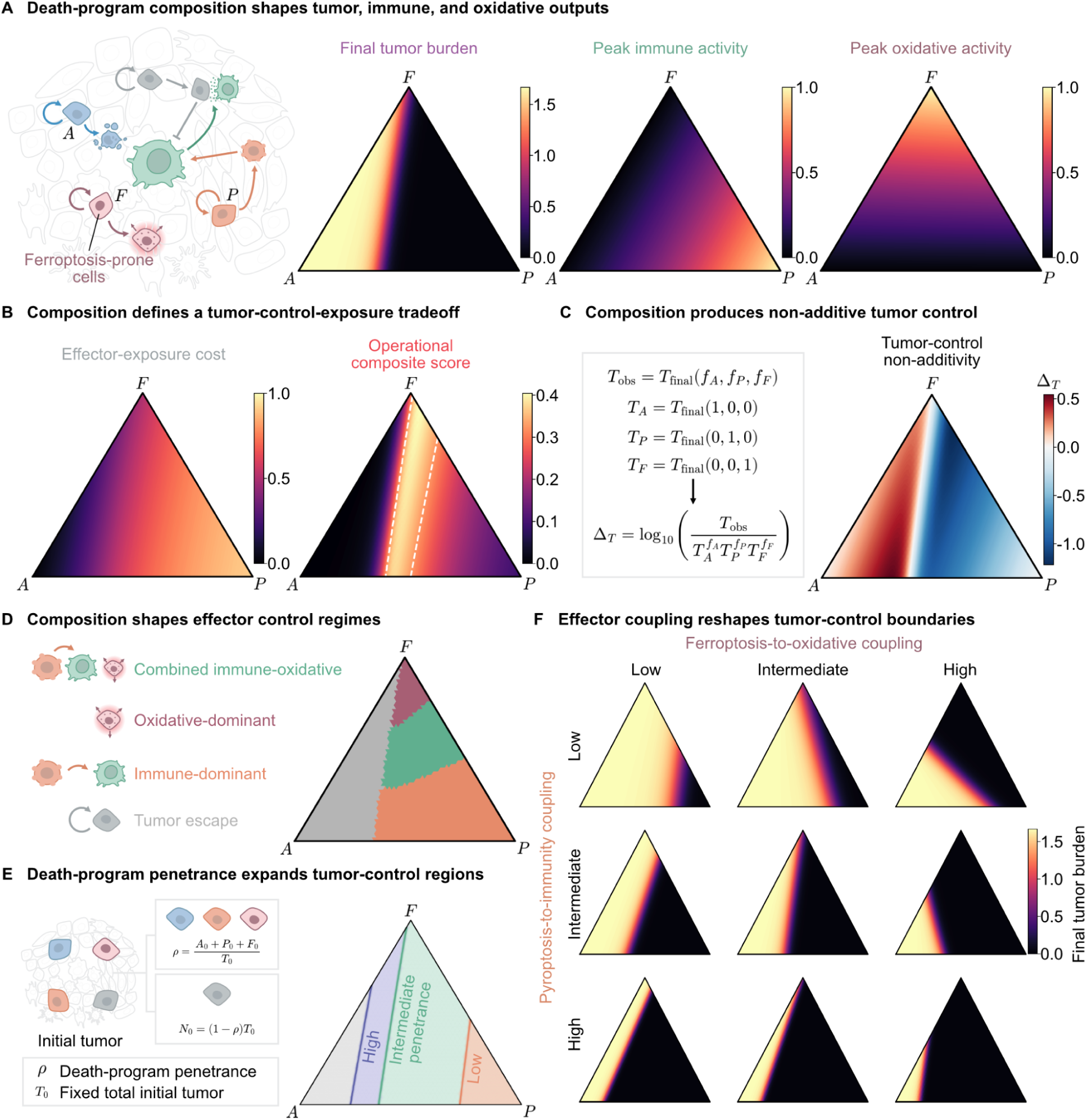
Ferroptosis provides an additional effector mechanism and non-additive control. **(A)** The model was extended to include apoptosis-prone cells (*A*), pyroptosis-prone cells (*P*), and ferroptosis-prone cells ( *F* ). Their initial ternary allocation was varied while the total death-programmed population, *A*_0_+*P*_0_+*F*_0_, and the non-programmed population, *N_0_*, were held fixed. At baseline, the three programs were assigned preferential downstream effects corresponding to direct removal, immune activation, and oxidative activity, respectively. Maps show final tumor burden, peak immune activity, and peak oxidative activity. Peak activities were normalized to their respective maxima for visualization. Pyroptosis- and ferroptosis-rich compositions preferentially increased immune and oxidative activity, respectively. **(B)** The efficacy-exposure score combines tumor-control benefit with a saturating exposure-cost function based on cumulative immune and oxidative activity. Under the baseline exposure weighting, the score identifies a high-scoring ferroptosis-rich region with a small pyroptosis-prone contribution. Dashed contours denote compositions reaching at least 80% of the maximum score. **(C)** Tumor-control non-additivity was evaluated against a log-additive reference constructed from the three pure-program states. Negative and positive values of Δ_T_ indicate synergistic and antagonistic effects on tumor control, respectively. These classifications describe collective tumor outcomes rather than microscopic interactions among individual death programs. **(D)** Compositions supporting tumor control were classified according to the relative contributions of immune-mediated and oxidative-activity-mediated killing. Similar endpoint tumor burdens could arise through immune-dominant, oxidative-dominant, or combined immune-oxidative control, whereas the remaining compositions fell into the tumor-escape regime. **(E)** Death-program penetrance was defined as 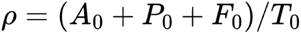 , the fraction of the initial tumor assigned to one of the three autonomous death programs, with 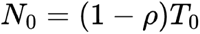 . Increasing penetrance expanded the range of ternary compositions supporting tumor control while preserving the relative composition of the death-programmed population. Colored boundaries indicated *T*_final_/*T*_0_ = 1, while the shaded regions indicate the penetrance required to reach the tumor-control regime, *T*_final_/*T*_0_≤1. **(F)** Pyroptosis-to-immunity coupling and ferroptosis-to-oxidative coupling were varied independently. Increasing either coupling strength expanded the composition region supporting tumor control, whereas strengthening both produced the broadest tumor-control landscape within the illustrated parameter regime.

### Temporal ordering and spacing shape cell death output dynamics

Having established how the composition of dying cell populations shapes collective outcomes, we next asked whether the timing of cell death could provide an additional dimension of control. The composition-based analyses above assumed that all death programs were active from the start. In biological and therapeutic settings, however, apoptosis, pyroptosis, and ferroptosis may be engaged at different times because of distinct activation kinetics, secondary conversion, or staged dosing (26, 59, 60). We therefore asked how induction order and temporal spacing reshape tumor and effector trajectories when initial death-program composition is held fixed.

To isolate timing effects from composition, we initialized equal apoptosis-, pyroptosis-, and ferroptosis-prone populations together with a fixed non-programmed population and imposed a stylized pulse-decay input for each program (**Fig. 4A, S4A**). Each input remained fully active for a finite interval before decaying exponentially. The corresponding input gated autonomous death of its assigned population, whereas pyroptosis- and ferroptosis-specific inputs additionally gated the generation of immune and oxidative activity, respectively. Pulse duration and decay timescale were held constant across schedules. Only program onset times were varied, isolating the effects of induction order and inter-event spacing from initial composition. Changing induction order produced distinct transient tumor, immune, and oxidative trajectories despite identical initial composition and matched pulse kinetics (**Fig. 4B, S4B**). In particular, sequential schedules temporally separated immune and oxidative responses and generated sequence-specific changes in tumor burden.

The distinct transient trajectories generated by different induction orders prompted us to examine whether sequential activation could also improve endpoint tumor control. When evaluated at a common simulation endpoint, all six sequential induction orders produced lower tumor burdens than simultaneous induction (**Fig. 4C, S4C**). However, sequential schedules also allowed less time for tumor regrowth following the final induction. To distinguish the effects of induction order from those of unequal observation windows, we compared tumor burdens at matched follow-up times after the final induction. Under these conditions, none of the six sequential schedules outperformed simultaneous induction, even when the matched follow-up interval was extended (**Fig. 4C, S4C**). Thus, although sequential activation does not necessarily improve endpoint tumor control, the distinct transient responses generated by different induction orders suggest that the timing of individual death programs can influence their functional contributions.

To further understand how the timing of a death program influences its contribution to tumor control, we performed a leave-one-program-out analysis using matched follow-up after the final induction. We quantified the contribution of each program by the increase in endpoint tumor burden upon its omission. Although all three death programs contributed positively to tumor control across the tested sequences, their contributions depended on their positions within the sequence. In particular, the contributions of pyroptosis and ferroptosis generally increased when these programs were activated later (**Fig. 4D, S4D**). These findings suggest that the functional contribution of a death program depends not only on its identity but also on the tumor state and effector dynamics established by previously activated death programs.

Beyond the order in which death programs are activated, the temporal separation between activation events may further influence their collective effects. To investigate this possibility, we systematically varied the total lag and its allocation between successive induction events in the *F* →*A*→*P* sequence. The total lag *L* = Δ*t*_1_+Δ*t*_2_ set the overall separation between induction events, whereas the lag-allocation parameter 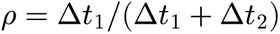 distributed that lag between the *F* →*A* and *A*→*P* intervals (**Fig. 4E**). Interestingly, although varying temporal spacing produced comparatively modest differences in endpoint tumor burden under matched follow-up, it substantially altered cumulative immune exposure (**Fig. S4E**). Thus, temporal spacing offered an additional means of diversifying effector responses without necessarily altering endpoint tumor burden substantially.

In summary, these findings reveal a temporal dimension of combinatorial interactions among cell death programs. Even when death-program composition remains fixed and endpoint tumor burdens are similar, varying the order and spacing of program activation can reshape transient population dynamics, alter the contributions of individual death programs, and diversify cumulative effector exposure. Thus, the collective consequences of cell death are encoded not only in the composition of dying cell populations but also in the temporal organization of their death programs.

**Fig. 4.**
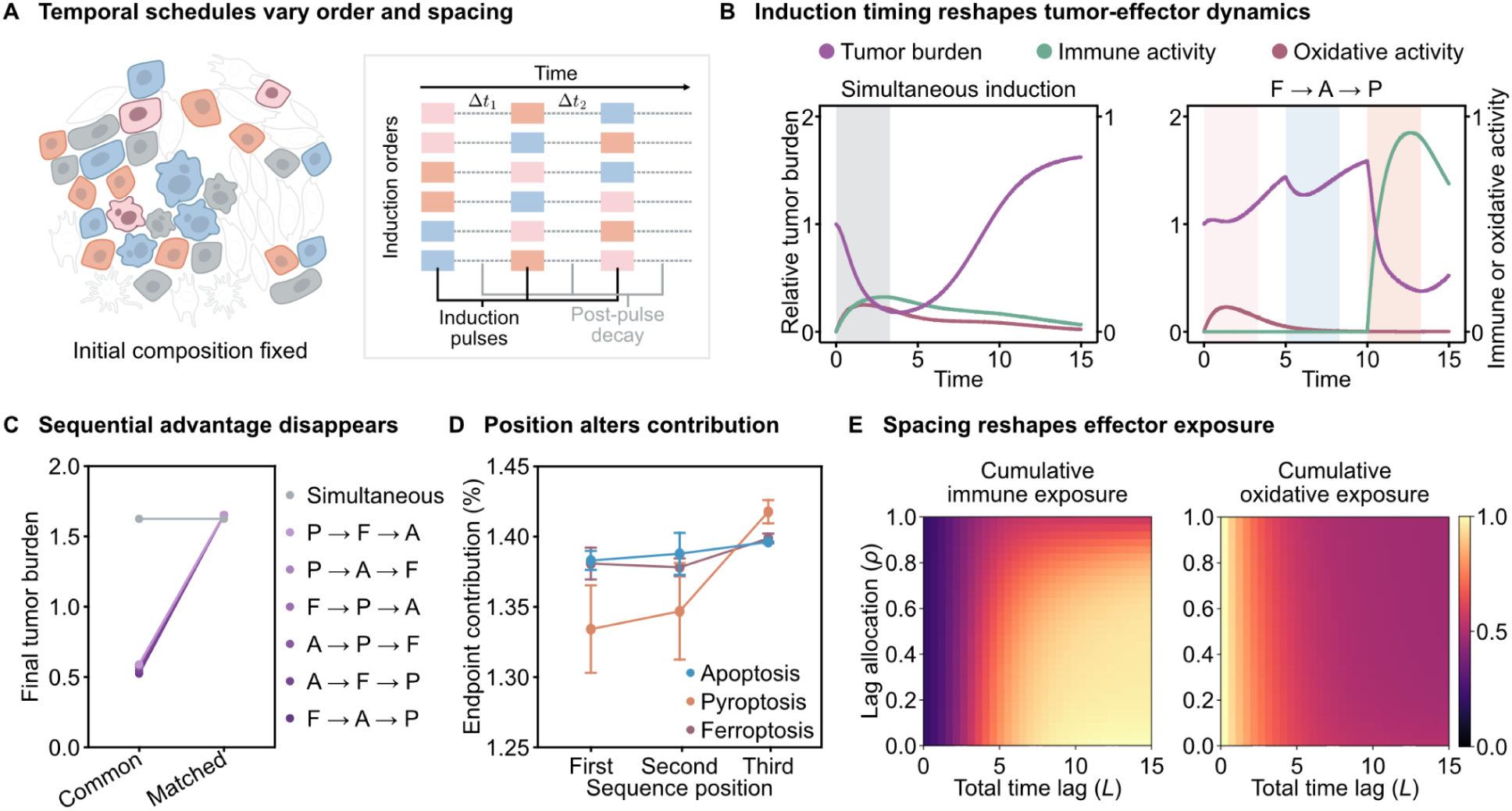
Temporal ordering and spacing shape cell death output dynamics. **(A)** The temporal-induction framework applies program-specific inputs for apoptosis, pyroptosis, and ferroptosis in different orders while holding the initial death-program composition fixed. Each program-specific input remains fully active for a defined pulse duration and subsequently decays exponentially. Pulse duration and decay timescale were held constant across schedules, whereas program onset times were varied. The intervals Δ*t*_1_ and Δ*t*_2_ specify the spacing between successive induction events. **(B)** Simultaneous and sequential induction produced distinct tumor, immune, and oxidative trajectories. Compared with simultaneous induction, the representative *F* →*A*→*P* schedule distributed death-program activity across a broader time window, temporally separated oxidative and immune responses, and generated repeated changes in tumor burden. **(C)** Endpoint tumor burden was compared using either a common simulation endpoint or a matched follow-up interval after each schedule’s final induction. All six sequential schedules produced lower tumor burdens than simultaneous induction under the common endpoint, whereas simultaneous induction achieved the greatest tumor control under matched follow-up. These comparisons illustrate how the observation interval influences the apparent efficacy of sequential induction. **(D)** Leave-one-program-out analysis quantifies the contribution of each death program to tumor control under matched follow-up. For program *X* in schedule *s*, endpoint contribution was defined as the increase in final tumor burden after omitting *X* from an otherwise matched schedule, normalized to the initial tumor burden. The contribution of a given program depended on its sequence position and generally increased with later induction, particularly for pyroptosis and ferroptosis. **(E)** Temporal spacing was examined for the *F* →*A*→*P* schedule using matched follow-up after the final induction. Total time lag, *L* = Δ*t*_1_+Δ*t*_2_ , specifies the overall separation between induction events, whereas lag allocation, 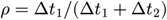, distributes that lag between the *F* →*A* and *A*→*P* intervals. Temporal spacing strongly influenced cumulative immune exposure while producing comparatively modest changes in endpoint tumor burden and cumulative oxidative exposure.

## Discussion

Returning to our opening question of why cells have so many ways to die, our study offers a systems-level perspective by demonstrating how the coexistence of distinct death programs enables diverse collective responses beyond the effects of the total number of dying cells alone. In the apoptosis-pyroptosis system, gradual changes in death-program composition or effector coupling produced sharp transitions between tumor escape and control, even as immune exposure changed progressively. This finding is qualitatively consistent with experimental observations that pyroptosis of fewer than 15% of tumor cells was sufficient to clear entire 4T1 tumor grafts in a lymphocyte-dependent manner (13, 14). Extending the framework to include ferroptosis further revealed how combinations of death programs can generate distinct effector-control regimes, synergistic or antagonistic interactions, and diverse efficacy-exposure tradeoffs. Moreover, varying the timing of death-program activation reshaped transient population dynamics and effector exposure.

An intriguing feature of these collective behaviors is their robustness to changes in the functional relationships among death programs. Although our baseline framework represents individual death programs through their predominant downstream effects, these effects are not mutually exclusive in biological systems. Moreover, different death programs can be dynamically coupled, as exemplified by the coordinated engagement of apoptotic, pyroptotic, and necroptotic machinery in PANoptosis (24, 25, 55–58). Our analyses incorporating overlapping downstream effects and dynamic interconversion among death-program states revealed that key patterns persist despite these additional layers of complexity. Therefore, the functional interplay among death programs, rather than their separation, is crucial for generating collective responses. Further exploration of how molecular and cellular interactions among death programs translate into population-level behaviors represents an interesting direction for future investigation.

We intentionally adopted a reductionist framework as a first step to disentangle the dynamical consequences of combinatorial interactions among cell death programs from other layers of biological complexity. While our PANoptosis-inspired extension captures aspects of cell-state plasticity, incorporating spatial organization, immune cell heterogeneity, and dynamically evolving tissue microenvironments could reveal additional collective behaviors. Furthermore, although our sensitivity analyses demonstrate the robustness of key qualitative findings across a range of kinetic parameters and modeling assumptions, the quantitative locations of dynamical boundaries and high-scoring compositions depend on the underlying parameters. Experimental measurements will therefore be important for quantitatively relating these behaviors to specific biological systems. In particular, the relationship between cumulative effector exposure and tissue injury remains to be established before the efficacy-exposure scores introduced here can be interpreted in the context of tissue toxicity.

Our findings highlight the importance of developing experimental approaches to systematically investigate mixed cell death. Although emerging technologies have enabled selective activation of individual death programs, controlling the identity, strength, composition, and timing of multiple death programs within a shared population remains experimentally challenging. Synthetic biology technologies, including regulated proteolysis, molecular uncaging, and targeted protein degradation, together with engineered cell systems, offer promising routes toward such programmable control (42–46). Combining these approaches with quantitative measurements of population dynamics and downstream effector activities could enable systematic investigations into how distinct death programs interact to shape tissue responses.

Lastly, from a broader perspective, our findings suggest that the biological significance of having multiple cell death programs may extend beyond providing different ways to eliminate cells. By varying which death programs occur, how strongly they act, in what proportions, and when, biological systems may generate distinct systems-level responses even with similar levels of cell death. From a translational perspective, how and when cells die may therefore be as important as how many cells a treatment kills. Understanding how death programs interact combinatorially may inform the design of therapies that seek to control not only cell death itself but also its functional consequences within tissues.

## Resource availability

### Lead contact

Requests for further information and resources should be directed to and will be fulfilled by the lead contact, Shiyu Xia.

### Data and code availability

All code and data supporting the findings in the main and supplementary figures will be deposited in Github (https://github.com/hyli321/mixedcelldeath) before publication of this paper. Any additional information required to reanalyze the data reported here is available from the lead contact upon request.

## Acknowledgments

We thank Michael Elowitz, former colleagues at the Elowitz lab, and members of the Shiyu Xia lab for stimulating discussions; Inna-Marie Strazhnik for graphical design; and Lauren Hughes, Kris Stangl, Sigrid Allen, and Marlyn Grant for administrative support. This work was supported by the Jane Coffin Childs Memorial Fund for Medical Research postdoctoral fellowship, the Burroughs Wellcome Fund Career Awards at the Scientific Interface, and generous startup funding from the University of California, Berkeley.

## Contributions

Conceptualization: S.X., H.L.; data generation: H.L., Y.G.; data analysis: H.L., Y.G., J.L., A.L., D.N., A.H.B.; figure preparation: H.L., Y.G.; writing and editing: S.X., H.L., Y.G., J.L., A.L., D.N., A.H.B., A.T.; supervision: S.X.

## Declaration of interests

The authors declare that they have no competing interests.

## Declaration of AI use

All scientific concepts, analyses and conclusions presented in this paper are the authors’ original work. The authors used Claude (Anthropic) and ChatGPT (OpenAI) only to improve the readability of the manuscript. The authors reviewed and edited all AI-assisted material and take full responsibility for the content of the paper.

## Notes

### Competing Interest Statement

The authors have declared no competing interest.

